# Plasma Multiomics Signatures of Olive Oil Consumption in Mild Cognitive Impairment

**DOI:** 10.64898/2026.12.15.774233

**Authors:** Amal Kaddoumi, Kamil Borkowski, Nour F. Al-Ghraiybah, Amer E. Alkhalifa, Melissa D. Boersma, Haocheng Ding, John W. Newman, Thomas S. Denney

**Affiliations:** Department of Pharmacology and Toxicology, Medical College of Georgia, Augusta University, Augusta, GA, USA; West Coast Metabolomics Center, University of California, Davis, Davis, CA, USA; Department of Chemistry and Biochemistry, Auburn University, Auburn, AL, USA; Department of Biostatistics, Augusta University, Augusta, GA, USA; United States Department of Agriculture, Agricultural Research Service, Western Human Nutrition Research Center, Davis, CA, USA; Department of Nutrition, University of California, Davis, Davis, CA, USA; Auburn University MRI Research Center, Department of Electrical & Computer Engineering, Auburn University, Auburn, AL, USA

## Abstract

Olive oil has been linked to improved cognitive and cerebrovascular function in individuals with mild cognitive impairment (MCI); however, the biological pathways underlying these effects remain poorly understood. This secondary analysis of a randomized, double-blind clinical trial used an integrated multiomics approach to characterize changes in circulating molecules after six months of olive oil consumption and to assess their associations with Alzheimer’s disease (AD)-related outcomes. Twenty-five participants with MCI consumed 30 mL/day of either extra-virgin olive oil (EVOO; n=13) or refined olive oil (ROO; n=12). Plasma collected at baseline and 6 months after olive oil consumption underwent mass spectrometry-based untargeted proteomics and metabolomics for broad metabolic coverage, along with targeted analysis of inflammatory lipid mediators. Integrated multivariate analysis of the combined groups 6 months after consumption identified coordinated signatures associated with immune response, HDL metabolism, and blood coagulation. Of the 483 molecular variables examined, 160 circulating proteins and metabolites correlated with the Clinical Dementia Rating–Sum of Boxes (CDR-SOB) and were grouped into eight molecular clusters. Clusters associated with immune regulation, coagulation, and bile acid metabolism were inversely correlated with CDR-SOB, whereas an inflammatory cluster characterized by anandamide and histamine was positively correlated. The taurocholic acid-characterized bile acid-associated cluster exhibited the strongest inverse correlation. Collectively, these findings suggest that sustained olive oil consumption is associated with coordinated changes in peripheral immune, inflammatory, vascular, and metabolic processes relevant to AD pathophysiology and cognition. Larger controlled longitudinal studies are warranted to validate these findings and establish their mechanistic relevance to brain health.

## Introduction

Alzheimer’s disease (AD) and related dementias (ADRD) are major neurodegenerative disorders whose prevalence is expected to increase in coming decades (1). Along with cognitive impairment, AD is characterized by amyloid plaques and neurofibrillary tangles (NFTs), blood-brain barrier (BBB) dysfunction, neuroinflammation, oxidative stress, and neuronal loss (2–4). Despite extensive research, effective preventive and therapeutic strategies remain scarce, and approaches targeting multiple pathological processes may offer novel approaches to prevent or halt AD progression.

Diet is a modifiable factor that may reduce AD risk or delay onset. Epidemiological and clinical studies suggest that adherence to the Mediterranean diet improves cognitive function and slows AD progression (5–7). Olive oil is a key component of the Mediterranean diet. Extra-virgin olive oil (EVOO), obtained from the first pressing of olive fruit, is primarily composed of a glycerol fraction (∼95%), rich in monounsaturated fatty acids, and a non-glycerol fraction (∼5%) containing phenolic compounds (8). EVOO phenolics have antioxidant properties that reduce reactive oxygen species and cellular oxidative damage (9–11). In AD mouse models, diets incorporating EVOO with low to high phenolic contents reduced brain Aβ- and tau-related pathologies, oxidative stress, and neuroinflammation, accompanied by improved memory (12–16). In humans, higher olive oil intake has been associated with lower total and mortality from cardiovascular disease, cancer, and neurodegenerative diseases (17). In Greeks with mild cognitive impairment (MCI), one year of high- or medium-phenolic EVOO also improved cognitive function and altered AD blood biomarkers (18, 19). We also reported that six months of EVOO consumption improved cerebrovascular function and brain functional connectivity in individuals with MCI, and that both EVOO and refined olive oil (ROO) improved memory and reduced blood AD biomarker levels (20). However, the peripheral biological pathways underlying these effects and their relationship to cognitive and brain function remain unclear.

AD pathophysiology involves complex interactions between central neurodegeneration and peripheral metabolism, and blood metabolomics have provided insights into the molecular processes underlying disease development and progression (21–23). Plasma multiomics, integrating proteomics, lipidomics, and metabolomics, offers a systems-level framework for characterizing coordinated responses to olive oil consumption. In aged tauopathy models, chronic EVOO supplementation altered peripheral lipid networks, mitochondrial bioenergetics, and bile acid metabolism (24) while network-based proteomic analyses have linked olive oil phytochemicals to AD-associated pathways involved in neuroinflammation, BBB integrity, and oxidative stress (25). Together, integrated plasma multiomics may identify circulating biomarkers and pathways linking olive oil consumption to neuroprotective phenotypes (26).

Here, we analyzed plasma from participants with MCI before and after six months of EVOO and ROO consumption (20) using proteomic, lipidomic, and metabolomic approaches. We first evaluated treatment-specific effects and then combined the EVOO and ROO groups to characterize overall olive oil-associated biological changes and their relationships with cognitive function.

## Methods

### Participants and study design

The demographic and clinical characteristics of the study participants, the inclusion and exclusion criteria, and the study design have been previously reported (20). The study protocol was approved by the Auburn University Institutional Review Board (IRB), and written informed consent was obtained from all participants before enrollment. The trial was registered with ClinicalTrials.gov (NCT03824197; Auburn University Research on Olive Oil for Alzheimer’s Disease [AU-ROOAD]).

The study included 26 men and women aged 55-75 years with MCI, defined as Mini-Mental State Examination (MMSE) scores of 24–30 with memory complaints and/or a Clinical Dementia Rating (CDR) score of 0.5. Only 25 participants completed the study. Participants were excluded if they were smokers or had clinically important medical or neuropsychiatric comorbidity. Patients with a cerebrovascular origin for dementia, such as a history of stroke, or those with major structural brain abnormalities such as tumors, alcohol and/or drug abuse, cerebrovascular pathology, other major psychiatric or neurological disorders, or renal problems were excluded from the study (20). Thirteen participants received 30 mL/day of The Governor EVOO, containing 1200 mg/kg of total polyphenols, for 6 months, whereas 12 participants received 30 mL/day of ROO (Bertolli® Extra Light Olive Oil), which had negligible polyphenol content (20). Participants consumed the olive oils raw, either by drinking or as part of their diet. Compliance was monitored through monthly interviews and returned empty vials. Fasting blood samples were collected with ethylenediaminetetraacetic acid at baseline and after 6 months to obtain plasma. In the presented secondary analysis, paired plasma samples from a subset of this cohort were analyzed using untargeted proteomics (n = 24; n = 12 per group), a targeted metabolomic assay for lipid mediators, including oxylipins and endocannabinoids (n = 20; n = 10 per group), and untargeted metabolomics (n = 10; n = 5 per group). Participants, investigators, and research staff remained blinded to treatment allocation, while a designated team member maintained the randomization code. All assays and analyses were conducted with participant treatment assignments masked.

### Sample preparation for LC-MS/MS proteomic analysis

Plasma was thawed on ice, and 10 µL was added to a High-SelectTM Top14 Abundant (Thermo Scientific; Cat#A36370) protein depletion mini spin column, which was rotated end-over-end at room temperature for 10 min, according to the manufacturer’s instructions. The liquid from the mini column was transferred to a PES 3K MWCO column (Thermo Scientific; Cat #88512), which was rinsed with water, 0.1N NaOH, and water again before use. The filtrate volume was reduced, then exchanged twice with 50 mM ammonium bicarbonate at 4 °c. The final sample volume was diluted to about 100 µl. A Bradford assay was performed on the sample (VWR; Cat# E530-1L), and 25 µg of the sample was reduced with DTT and alkylated with iodoacetamide. The chloroform-methanol extraction of proteins was used to dissolve the proteins in 100 mM Triethylammonium bicarbonate, and the proteins were digested with MS-grade trypsin (Promega) at 37 °C overnight (27). Then, 20 µL of a TMT sixplex label reagent (Thermo Scientific; Cat# 90061) was added to the samples twice over 1 h, and the reaction was quenched with 5% hydroxylamine for 15 min. Sample labeling was verified to be>95% for 6 individually tested samples. The samples were combined and subjected to speed-vacuum concentration to remove excess acetonitrile. The samples were cleaned up with STAGE-tips (28) using 10 mM ammonium formate (pH 10) in water/acetonitrile, yielding 4 fractions. Acetic acid was added to lower the sample pH, and the eluent was dried at medium heat for 1-3 h in a Savant 1200 speed vacuum before analysis to reduce the acetonitrile volume.

Samples were analyzed on an Orbitrap Exploris 240 mass spectrometer equipped with an EASY-Spray PepMap RSLC C18 2 µm, 100 Å column, a nano UltiMate 3000 binary pump and autosampler, and an Acclaim PepMap 100 Å C18 3 µm trapping column. The gradient solvent system consists of 0.1% (v/v) formic acid (FA) in water (buffer A) and 0.1% (v/v) FA in 80% acetonitrile and 20% water (buffer B). Peptide samples were separated at a flow rate of 300 nL/min with a 115 min segmented gradient as follows: 3.5% (v/v) buffer B for 12 min, to 28% buffer B at 65 min, to 60% buffer B at 89 min, to 98% buffer B at 90 min and held for 4 min, to 3.5% buffer B in 1 min, and 20 min re-equilibration at 3.5% buffer B. Full MS scans were acquired with an m/z range of 300−1200 and a mass resolution of 120,000, with advanced peak width determination enabled and RunStartEasyIC. The normalized automatic gain control (AGC) target was set to 300%, and the RF lens to 70%, with a maximum injection time of 60 ms per scan. The tandem mass spectrometry product ion spectra (i.e., TMS MS2) experiment used a 2 s cycle time; the charge state filter was set to 2-5, the application mode to peptide, the intensity filter to a minimum of 5000, and automatic dynamic exclusion was utilized. The resolved fragments were scanned at a mass resolution of 30,000, a normalized AGC target standard, and a normalized HCD collision energy of 36%. The isolation window was 1.7 m/z.

All raw data were processed using Proteome Discoverer (version 2.5.0.400) and searched with Sequest HT and Mascot against the human and PD_contaminants_2015 databases. Carbamidomethylation was set as a static modification, and oxidation of M was set as a dynamic peptide modification. N-terminal acetylation, methionine loss, and methionine loss with acetylation were set as dynamic protein N-terminal modifications. Enzyme specificity was set to trypsin with a maximum of three missed cleavages. Percolator validation was applied. Default settings were used, except that label-free quantification (LFQ) was enabled (Minora Feature Detector, Feature Mapper, Precursor Ions Quantifier), and Precursor Detection was enabled. Proteins identified as ‘master’ with at least two peptides were retained for further analysis.

### Sample preparation for LC–MS/MS targeted lipidomic analysis

Non-esterified oxylipins, endocannabinoids, and polyunsaturated fatty acids were extracted from 50 µL of plasma by protein precipitation with a methanol/acetonitrile mixture (1:1 v/v) and quantified by ultra-performance liquid chromatography coupled with mass spectrometry (UPLC-MS/MS) using internal standard methods (29). Briefly, 50 µL of plasma was mixed with 5 µL of BHT/EDTA (1:1 methanol:water), 5 µL of 1250 nM deuterated oxylipins and endocannabinoid surrogates in methanol, and 5 µL of 1-cyclohexyl ureido, 3-dodecanoic acid (CUDA) and 1-phenyl ureido 3-hexanoic acid (PUHA) at 5 µM in 1:1 methanol:acetonitrile. Samples were then homogenized by vigorous addition of 185 µL of 1:1 methanol:acetonitrile, incubated at −20 °C for 30 min, and centrifuged at 15,000 × g for 10 min to remove precipitated proteins. The supernatant was filtered through 0.2 µm PVDF 96-well filter plates and collected for LC-MS/MS analysis. Residues in extracts were separated on a 2.1 mm x 150 mm, 1.7 µm BEH C18 column (Waters, Milford, MA) and detected by electrospray ionization with multi-reaction monitoring on an API 6500 QTRAP (SCIEX; Redwood City, CA). Quantification was performed using 7-9-point calibration curves of authentic standards, based on modifications of previously reported methods (29). MS data were analyzed using Multiquant 3.0.3 software (Sciex). Method performance was assessed by routine analysis of blanks and replication of reference materials, with analytical methods corrected for the performance of analytical surrogates. Analytical surrogate performance was generally consistent with historical method performance and met historical expectations of 60 – 120%.

### Sample preparation for Metabolomics LC-MS/MS metabolomic analysis

Polar metabolites were extracted from 20 µL of plasma and analyzed by hydrophilic interaction liquid chromatography (HILIC)-based UPLC-MS. Metabolomic profiling was performed in both positive and negative electrospray ionization modes. In positive ionization mode, samples were analyzed on an Agilent 6530B quadrupole time-of-flight (QTOF) MS, whereas negative ionization mode analyses were performed on an Agilent 6550 QTOF MS. Extracted samples were reconstituted in water with 20% acetonitrile containing 37 deuterated internal standards and 1 cyclohexyl-ureido, 3-dodecanoic acid (Sigma-Aldrich, St. Louis, MO). Analytes were separated on a 2.1 x 50 mm, 1.7 µm Acquity UPLC BEH amide column protected with an Acquity BEH amide guard column (Waters Corporation, Milford, MA) using an Agilent 1260 Infinity HPLC (Agilent Technologies) interfaced with a 6600 QTOF (SCIEX, Framingham, MA) mass spectrometer.

Raw metabolomic data were processed using MS-DIAL version 4.24. Metabolite identification levels were assigned according to the Metabolomics Standards Initiative (MSI) criteria. MSI level 1 identifications were based on MS/MS, accurate precursor mass, and retention time matching to authentic standards. MSI level 2 identifications were based on accurate precursor mass and MS/MS spectral matching without retention time confirmation. MSI level 3 identifications were assigned using accurate precursor mass and retention time matching without MS/MS confirmation. MSI level 4 represented sugar class-specific identifications without retention-time confirmation of exact sugar identity, while MSI level 5 corresponded to unknown compounds.

### Statistical analysis

Proteomic, lipidomic, and metabolomic datasets were analyzed independently and then integrated for multiomics analysis. Treatment allocation and participant identifiers were coded prior to analysis to ensure blinded data processing and statistical evaluation. Unless otherwise stated, analyses were performed using JMP v19.0 (SAS Institute, Cary, NC). Prior to analysis, data were tested for outliers using the robust Huber *M* test, and missing data were imputed using multivariate normal imputation for variables that were at least 75% complete. Imputation enabled multivariate analysis, and non-imputed data were used for univariate analyses. Additionally, variables were normalized, centered, and scaled using Johnson’s transformation, and normality was verified using the Shapiro–Wilk test. Factorial analysis was applied for univariate comparison and for testing of differential effect of the two olive oil groups (treatment x group interaction). The model was adjusted for sex, age, BMI, and the subject (20) (to ensure proper pre- and post-treatment comparison). Multiple comparison control was accomplished with the false discovery rate (FDR) correction method of Benjamini and Hochberg with a q = 0.2 (30).

For Figures 1, 2, S1, and S2, log2-transformed proteomic and lipidomic data were analyzed as within-subject changes (6 months minus baseline) using the R package “limma” (31). Treatment groups were compared using EVOO as the reference (Figures S1 and S2), and the overall change after olive oil consumption was tested in the combined groups (Figures 1 and 2), with Benjamini–Hochberg FDR correction (30). The lipidomic analysis was additionally adjusted for analytical batch.

**Figure 1.**
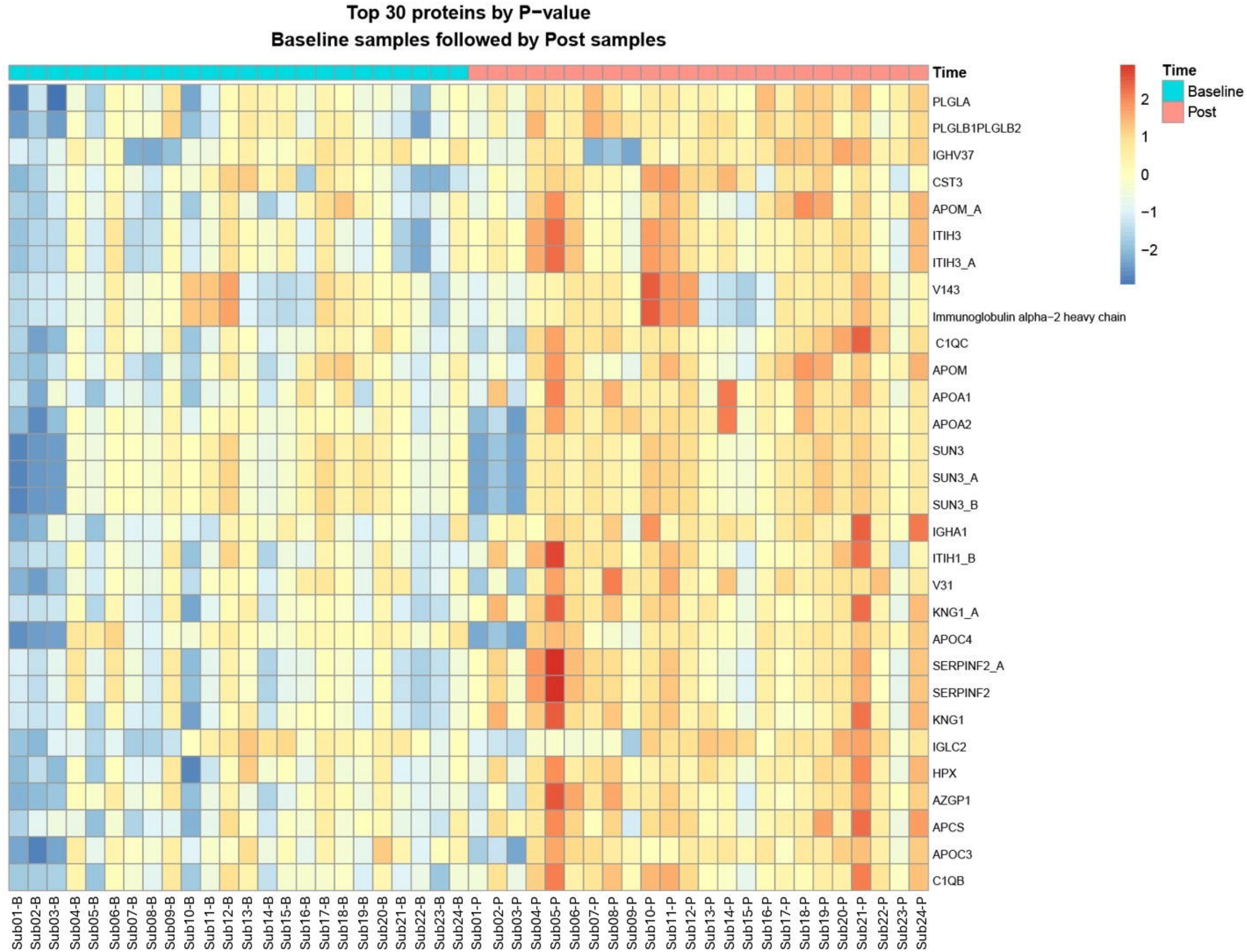
Heatmap profile of the top 30 proteins after 6 months of olive oil consumption, compared with baseline values. Proteins linked to immune pathways, particularly those of the innate immune system, were significantly increased after 6 months of olive oil consumption.

**Figure 2.**
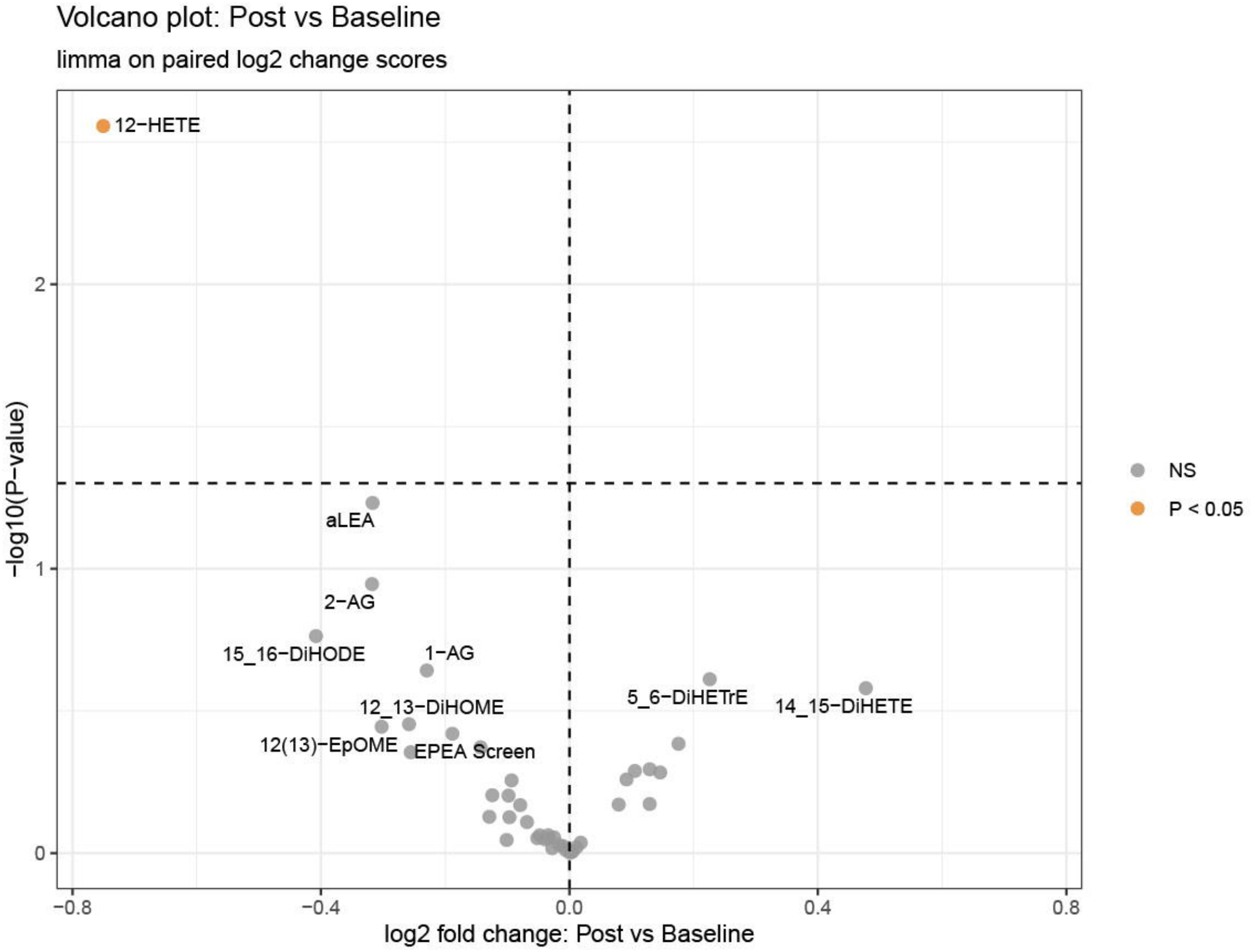
Volcano plot from the lipidomic analysis. After 6 months of olive oil consumption, only 12-HETE showed a significant decrease compared with baseline values.

Partial least squares discriminant analysis (PLS-DA) was used to integrate proteomics and targeted lipidomics to explain the effect of the olive oil treatment. For this analysis, the EVOO and ROO groups were combined. The PLS-DA model was built using the non-linear iterative partial least squares algorithm with K-fold cross-validation (k = 7). For clarity, only variables with a variable importance in projection (VIP) score ≥ 0.8 were displayed on the loading plot.

Linear regression was used to correlate plasma proteins and lipid mediators with brain function measures reported in (20). This analysis was adjusted for age, sex, and BMI with FDR correction as described above. To facilitate visualization and interpretation, 160 metabolites and proteins were collapsed into highly correlated cluster components using a divisive hierarchical algorithm based on Principal Component Analysis (PCA), functionally equivalent to SAS’s PROC VARCLUS. Cluster components were subjected to regression analysis as described above.

## Results

### Olive oil treatment changes markers of immune response, HDL metabolism, and blood coagulation

Initial analyses compared olive oil-associated molecular changes between the EVOO and ROO groups. **Supplementary Figures S1 and S2** present the volcano plot and heatmap, respectively, summarizing the comparative proteomic profiles of the EVOO and ROO groups after 6 months of olive oil consumption. Of the 310 proteins with nominal changes (p < 0.05), none passed FDR correction. Lipidomic data yielded similar results.

Because both groups share the same fat content (monounsaturated fatty acids), we subsequently combined the EVOO and ROO groups to compare changes after 6 months with baseline values. Proteins that increased after 6 months of olive oil consumption (pFDR < 0.05; FC ≥ 1.5) are listed in **Supplementary Table S1**, with the top 30 presented as a heatmap in **Figure 1**. Reactome enrichment analysis showed that the most prominent affected biological pathways included complement-mediated immune system pathways and the innate immune system (**Supplementary Table S2**). Lipidomic analysis identified only 12-HETE as significantly decreased (p = 0.0028; **Figure 2**), but it did not pass FDR correction.

To further elucidate the effects of olive oil, we integrated proteomic, lipidomic, and metabolomic findings from 19 participants. Partial least squares discriminant analysis (PLS-DA; **Figure 3**) identified proteins and lipid metabolites/mediators that distinguished participants before and after treatment. Of the 250 proteins and 44 oxylipins and endocannabinoids analyzed, 225 had a VIP score ≥ 0.8. To facilitate visualization and interpretation, we grouped these factors using unsupervised clustering, resulting in 18 clusters (**Supplementary Table 3**). The clusters encompassed plasma bioactive lipids, complement and humoral immunity, hemostatic-fibrinolytic balance, HDL transport, and cytoskeletal dynamics.

**Figure 3.**
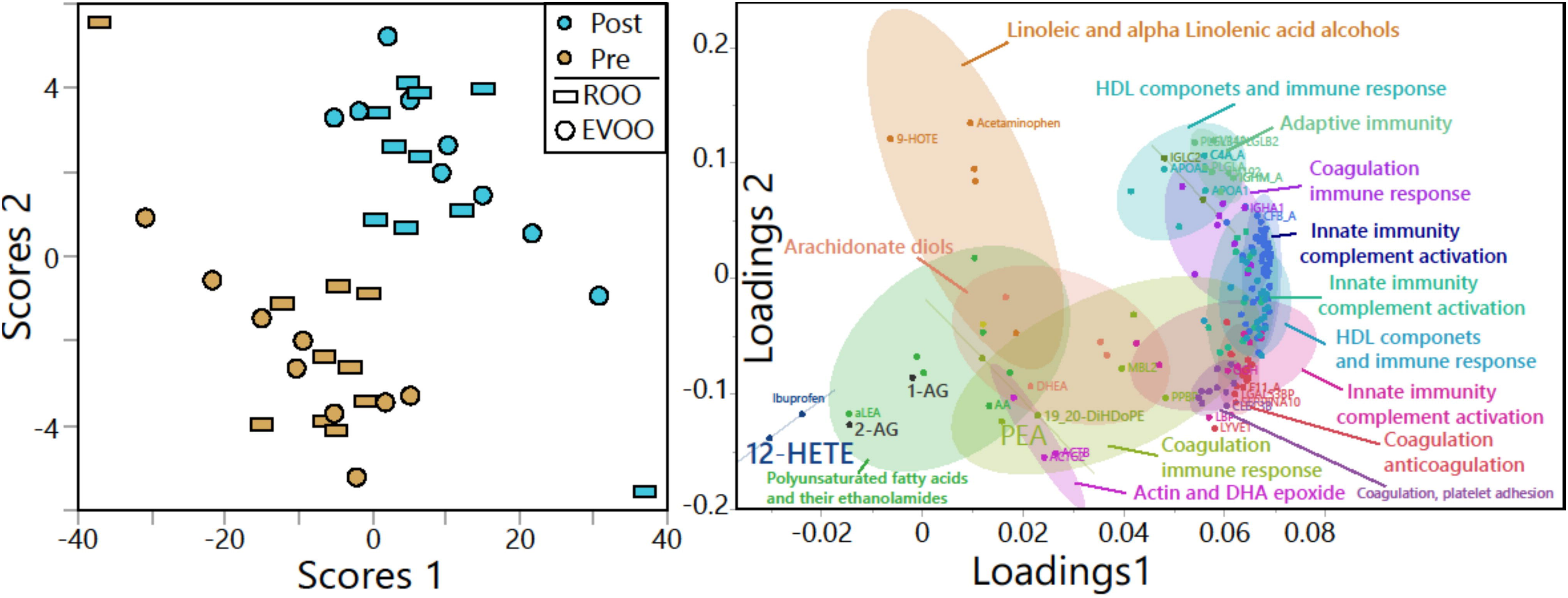
Olive oil treatment changes markers of immune response, HDL metabolism, and blood coagulation. Partial least squares (PLS) discriminant analysis shows plasma proteins and lipid mediators that explain differences between pre- and post-olive oil consumption in MCI subjects. The score plot (left panel) shows the distribution of subjects in multivariate space, with colors and shapes indicating pre- and post-treatment and the type of olive oil used. The loading plot (right panel) shows the proteins and lipid mediators that contribute to pre- and post-treatment separation. Only factors with VIP≥0.8 are shown for clarity of presentation. To facilitate visualization and interpretation, we grouped factors with VIP>0.8 using unsupervised clustering (highlighted with colored spheres) and assessed each cluster’s overall function through a literature search. The VIP of each factor used in the analysis and the cluster parameters are shown in Supplementary Table 3.

A notable feature of the plasma proteomic response to olive oil consumption is the coordinated remodeling of circulating innate and adaptive immune protein networks (Clusters 1, 6, 9, 10, 14, and 18). The largest module (Cluster 1; 63 analytes) brings together classical and alternative complement proteins (C1q, C1r, C1s, C3, CFB) and acute-phase reactants (APCS, SERPINA1, SERPINA3), with plasma complement factor H (CFH) serving as its center point. Concurrent increases were observed in circulating immunoglobulins (IGHM, IGHG1, IGHG2, IGHA1, IGLC2) and plasminogen-related proteins (PLGLB1/2, VIP = 1.99; PLGLA, VIP = 1.69).

Across Clusters 2, 4, 11, and 16, olive oil was associated with an interconnected plasma network involving hemostatic, fibrinolytic, and extracellular matrix (ECM) proteins. Anticoagulant and profibrinolytic proteins, including protein C (PROC; VIP = 1.17), antithrombin-III (SERPINC1; VIP = 0.91), SERPINA10 (VIP = 1.51), tetranectin (CLEC3B; VIP = 1.21), and plasminogen (PLG; VIP = 0.92), were elevated, alongside coagulation factors (F2, F11, FGA, FGB) and ECM proteins (HABP2, 1-R² ratio = 0.067; FBLN1, VIP = 1.08; ECM1, VIP = 1.14). Plasma lymphatic vessel endothelial hyaluronan receptor 1 (LYVE1; VIP = 1.80) also showed strong VIP weighting.

In parallel, plasma metabolomics also showed elevated endocannabinoids, N-acylethanolamides, and cytochrome P450 (CYP450)-derived epoxy fatty acids (Clusters 3, 5, 8, 11, 13, and 17). Specifically, plasma palmitoylethanolamide (PEA; VIP = 1.81), α-linolenoyl ethanolamide (aLEA; VIP = 1.79), 2-arachidonoylglycerol (2-AG; VIP = 1.71), docosahexaenoyl ethanolamide (DHEA/synaptamide; VIP = 1.22), and anandamide (AEA; VIP = 0.91) increased alongside epoxylipids and vicinal diols, including 19,20-DiHDoPE (VIP = 1.32), 19(20)-EpDPE (VIP = 1.11), and 14,15-DiHETrE (VIP = 1.02). Higher plasma levels of HDL-associated apolipoproteins (APOA1, VIP = 1.20; APOA2, VIP = 1.78; APOM, VIP = 1.12; CLU, VIP = 0.80; Clusters 9 and 12) and cytoskeletal actins (ACTG2, VIP = 2.43; ACTB, VIP = 2.39; Cluster 7) were also observed.

Overall, olive oil treatment increased approximately 70 proteins involved in immune regulation, blood coagulation, complement activation, and HDL particle composition. In contrast, treatment decreased levels of the pro-inflammatory oxylipin 12-HETE.

To incorporate data from analytical platforms with limited sample coverage, we used ANOVA to assess the effects of olive oil consumption (**Supplementary Table 4**). Thirteen metabolites differed between pre- and post-treatment at p < 0.05 but did not remain significant after FDR correction. Therefore, these findings should be interpreted with caution. Metabolites with decreased levels included taurine, riboflavin, propionylcarnitine, pantothenic acid, hypoxanthine, 5’-methylthioadenosine, histamine, glycerophosphocholine, carnitine, kynurenic acid, kynurenine, and N-methylalanine.

Multivariate analysis identified factors that contributed to the discrimination between pre- and post-treatment profiles despite non-significant p-values in univariate approaches such as ANOVA. Several factors showed this pattern, with the actin cytoskeleton proteins ACTG2 and ACTB exhibiting the largest discrepancy between PLS-DA VIP scores and ANOVA p-values (**Supplementary Figure S3**). Adding ACTG2 as a covariate to the ANOVA model improved the p-values for several proteins, most notably GPD1, KRT2, and PZP (**Figure S4**).

### Proteins and metabolites influenced by olive oil consumption are associated with CDR-SOB

To further investigate how olive oil treatment may influence AD outcomes, we examined correlations between detected plasma proteins and metabolites and AD plasma biomarkers and other measurements (20). Among the 483 variables tested, the number of associations identified for each AD outcome and biomarker were as follows: Aβ42/Aβ40 (17), Aβ40 (1), Aβ42 (25), BBB permeability (14), brain functional connectivity (15), CDR (41), CDR-SOB (160), MMSE (16), NFL (13), pTau181 (1), p-tau/tau (1), Tau (11), and WMS-IV (16). All Spearman associations with AD markers and outcomes are provided in **Supplementary Table 4**.

To facilitate visualization and interpretation, we grouped proteins and metabolites significantly associated with CDR-SOB through unsupervised clustering and converted them into cluster components. The 160 variables significantly correlated with CDR-SOB formed eight clusters **(Supplementary Table 5; Figure 4)**. The clustering algorithm incorporated both positive and negative associations. For example, Cluster 2 includes both fibronectin and 12-HETE, which is negatively correlated with fibronectin.

**Figure 4.**
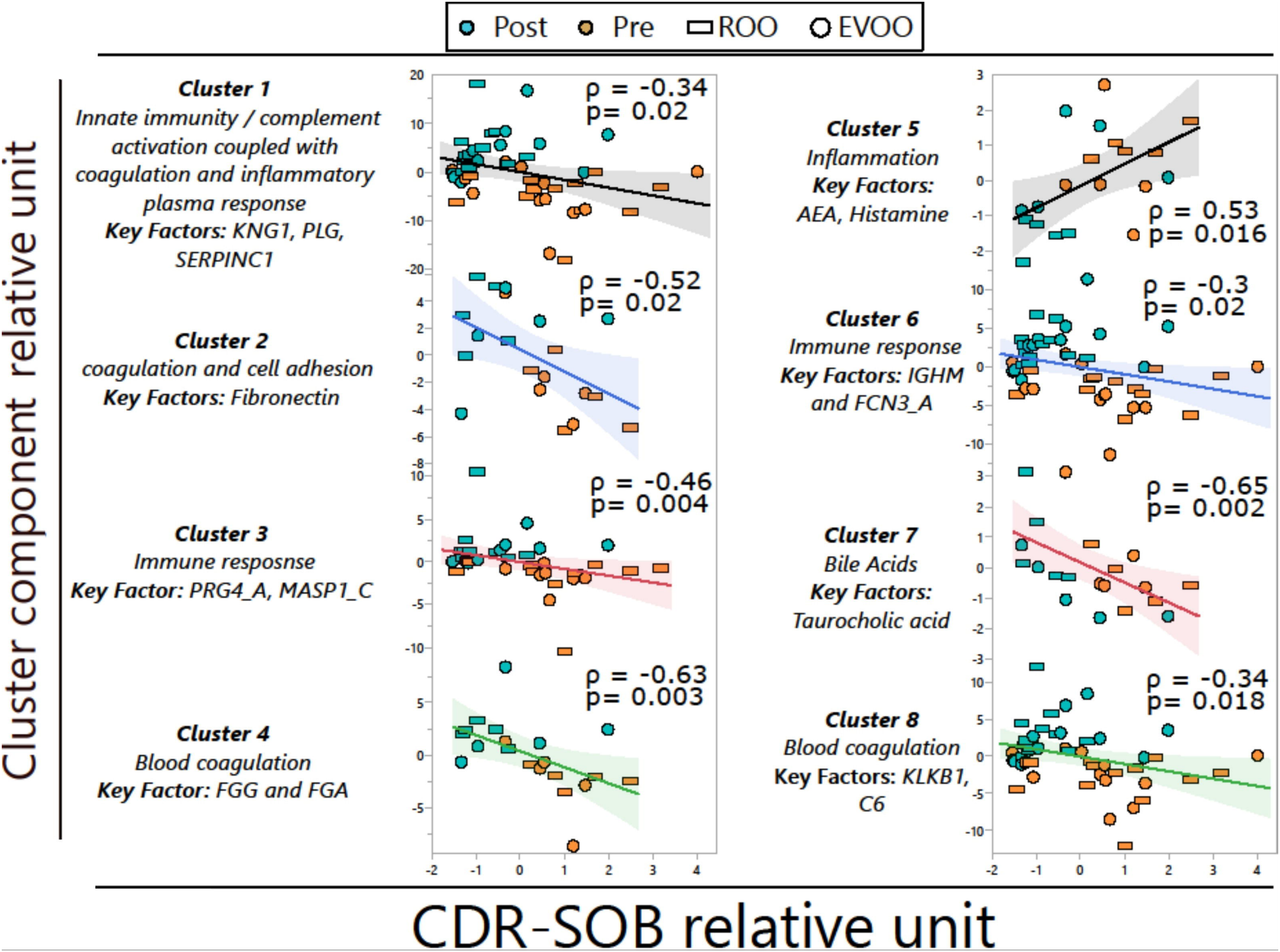
Associations of plasma metabolites with CDR-SOB. To facilitate visualization and interpretation, 160 metabolites and proteins were collapsed into 8 correlative cluster components. The following number of metabolites and proteins were included in each cluster: Cluster 1 -64; Cluster 2 -15; Cluster 3 -15; Cluster 4 - 14; Cluster 5 -3; Cluster 6 - 21; Cluster 7 - 3; Cluster 8 - 25. The coloring for the subjects is similar to that described in Figure 3, indicating pre- and post-olive oil consumption. All cluster members and their correlative structure are described in Supplementary Table 5. The Spearman’s ⍴ and p values for each cluster component association with CRD-SOB are indicated.

Overall, clusters containing metabolites and proteins involved in immune response, blood coagulation, and bile acid metabolism were negatively associated with CDR-SOB. These included immune (clusters 1, 3, and 6), inflammatory (cluster 5), coagulation (clusters 1, 2, 4, and 8), and metabolic (cluster 7) pathways. Coagulation-associated clusters containing fibrinogen (FGA and FGG), kallikrein–kinin and fibrinolytic proteins (KLKB1, KNG1, and PLG), and complement-related factors showed inverse correlations with CDR-SOB. Similarly, immune-response clusters containing MASP1, FCN3, and IGHM were inversely associated with clinical severity. Only Cluster 5, which contained AEA and histamine, showed a positive association with CDR-SOB. The bile-acid cluster characterized by taurocholic acid showed the strongest inverse association with CDR-SOB (ρ = -0.65, p = 0.002).

## Discussion

Accumulating evidence supports the potential neuroprotective and cerebrovascular benefits of olive oil consumption. Several preclinical and clinical studies have reported that EVOO and its phenolic compounds support brain and cerebrovascular function in preclinical models of AD and in humans with MCI (12–20). In our previous clinical study, six months of ROO or EVOO consumption was associated with improvements in cognitive and functional outcomes in individuals with MCI, as measured by the CDR-SOB, and with reduced Aβ and tau ratios (20). These findings suggest that monounsaturated fats may contribute to these effects (20). EVOO in particular was associated with enhanced brain functional connectivity and reduced contrast agent extravasation on CE-MRI, indicating improved coordination of brain regions and enhanced BBB integrity, respectively, and suggesting a role for EVOO’s phenolic content. To better understand how olive oil influences changes in AD-linked pathways, we conducted proteomic and metabolomic (targeted lipidomics and untargeted metabolomics) analyses of plasma samples from individuals with MCI in our published study (20).

Although no significant molecular differences were detected between the EVOO and ROO groups, this finding does not exclude potential contributions from EVOO-specific phenolic constituents. The relatively small sample size may have limited the statistical power to detect differences between the two olive oils. Nevertheless, the shared fatty acid composition of EVOO and ROO suggests that monounsaturated fatty acids contribute to the observed peripheral molecular changes. Thus, we combined the two groups (EVOO + ROO) and compared post- vs. pre-olive oil consumption. The coordinated changes in circulating protein abundance were primarily related to pathways involving innate immunity, while targeted lipidomics added another dimension through the significant reduction in 12-HETE. As an arachidonic acid-derived oxylipin produced through 12-lipoxygenase activity, 12-HETE plays a role in platelet activation, inflammatory signaling, and vascular responses (32, 33).

The integrated findings indicate broad changes in plasma bioactive lipids, complement and humoral immunity, hemostatic-fibrinolytic balance, HDL transport, and cytoskeletal dynamics. These circulating pathways are increasingly recognized as important peripheral factors in prodromal cognitive decline (34).

The coordinated remodeling of circulating innate and adaptive immune protein networks is particularly notable. Because CFH deficiency can permit unchecked complement activation and synapse loss in prodromal dementia (35), co-upregulation of plasma CFH and C4b-binding protein (C4BPB/A) would be consistent with a regulated complement response capable of preserving opsonization while limiting bystander vascular or tissue injury. Concurrent increases in circulating immunoglobulins and plasminogen-related proteins also suggest enhanced humoral surveillance and peripheral proteolysis (35).

The interconnected network of hemostatic, fibrinolytic, and ECM proteins provides another potential link between the circulating response to olive oil and AD-related processes. This pattern of coagulation- and fibrinolysis-associated proteins may be relevant to Aβ-associated microvascular fibrin persistence and plasmin-mediated Aβ degradation (36). In addition, the strong VIP weighting of plasma LYVE1 points to possible involvement of endothelial and meningeal/perivascular lymphatic clearance pathways (36–38).

Changes in circulating bioactive lipid mediators provide an additional perspective on the response to olive oil. Circulating PEA and synaptamide help suppress glial neuroinflammation, reduce oxidative stress, and support synaptic plasticity (39, 40), while CYP450-derived epoxyeicosatrienoic derivatives act as endothelium-derived vasodilators that enhance microvascular perfusion and neurovascular coupling (41). Taken together, these coordinated changes in plasma lipid mediators align with pathways implicated in neuroprotection and cerebrovascular function (40).

Changes in HDL-associated apolipoproteins and cytoskeletal actins further support a remodeling of pathways relevant to vascular function. Circulating HDL apolipoproteins help promote reverse cholesterol transport, endothelial nitric oxide bioavailability, and peripheral Aβ chaperoning (42). Higher plasma actin levels, potentially carried within extracellular vesicles, may reflect vascular smooth muscle adaptation, endothelial cytoskeletal reorganization, or phagocytic motility.

The associations between molecular signatures and CDR-SOB further highlight how olive oil may affect immune, inflammatory, coagulation, and metabolic pathways, all of which have been implicated in AD pathophysiology (43–50). The positive association between the inflammatory cluster characterized by anandamide and histamine and CDR-SOB is consistent with the previously observed association between histamine and cognitive impairment (51). The strong inverse association between the bile-acid cluster characterized by taurocholic acid and CDR-SOB suggests a potentially important link between bile-acid metabolism and cognitive status (52). Together, these findings complement the proteomic and metabolomic results and suggest that olive oil consumption was associated with coordinated changes in peripheral immune, inflammatory, vascular, and metabolic processes linked to improved memory function (20).

In conclusion, these integrated omics findings suggest that olive oil may influence interconnected peripheral immune, lipid-metabolic, and vascular processes related to AD pathophysiology. These findings should be interpreted as changes in circulating molecular profiles. Further studies are needed to confirm these findings and connect these changes directly to brain pathways, BBB function, Aβ and tau levels, and memory function. Larger-sample, longitudinal studies with a non-olive oil control arm are also needed to confirm these findings.

## Acknowledgements

We thank Uri Keshet, Luis Valdiviez, and Jeramiah Wells of the UC Davis West Coast Metabolomics Center for supporting the acquisition of the untargeted metabolomic dataset.

## Author contributions

Conceptualization, AK; methodology, AK and TSD; formal analysis, AK, KB, MDB, and JWN; data analysis, AK, KB, NFA, MDB, HD, and JWN; writing—original draft preparation, AK, KB, NFA, and AEA; writing—review and editing, AK, KB, NFA, AEA, MDB, HD, JWN and TSD; supervision, AK; project administration, AK; funding acquisition, AK.

## Ethical considerations

The study “Auburn University Research on Olive Oil for Alzheimer’s Disease (AU-ROOAD)” was conducted in accordance with the Declaration of Helsinki and approved by the Institutional Review Board of Auburn University (protocol code 18-466 MR 1901, date of approval 28 January 2019).

## Consent to participate

Written informed consent was obtained from all participants before enrollment.

## Consent for publication

Not applicable

## Data availability

Most data are presented in the supplementary material. Additional data not included in the manuscript will be made available upon request from the corresponding author.

---

Figure S1. Volcano plot showing changes in proteomic profiles of the EVOO and ROO groups after 6 months of olive oil consumption.

Figure S2. Heatmap profile showing changes in proteomic profiles of the EVOO and ROO groups after 6 months of olive oil consumption.

Figure S3. Relationship between PLS-DA VIP scores and ANOVA p-values.

Figure S4. Relationship between ANOVA p-values in models with and without ACTG2 adjustment.

## References

1. Alzheimer’s Disease Facts and Figures 2026 [Available from: https://www.alz.org/alzheimers-dementia/facts-figures.

2. Nelson AR, Sweeney MD, Sagare AP, Zlokovic BV. Neurovascular dysfunction and neurodegeneration in dementia and Alzheimer’s disease. Biochim Biophys Acta. 2016;1862(5):887–900.

3. Montagne A, Barnes SR, Sweeney MD, Halliday MR, Sagare AP, Zhao Z, et al. Blood-brain barrier breakdown in the aging human hippocampus. Neuron. 2015;85(2):296–302.

4. Jack CR, Jr., Knopman DS, Jagust WJ, Petersen RC, Weiner MW, Aisen PS, et al. Tracking pathophysiological processes in Alzheimer’s disease: an updated hypothetical model of dynamic biomarkers. Lancet Neurol. 2013;12(2):207–16.

5. Scarmeas N, Stern Y, Mayeux R, Manly JJ, Schupf N, Luchsinger JA. Mediterranean diet and mild cognitive impairment. Arch Neurol. 2009;66(2):216–25.

6. Gu Y, Nieves JW, Stern Y, Luchsinger JA, Scarmeas N. Food combination and Alzheimer disease risk: a protective diet. Arch Neurol. 2010;67(6):699–706.

7. Scarmeas N, Stern Y, Tang MX, Mayeux R, Luchsinger JA. Mediterranean diet and risk for Alzheimer’s disease. Ann Neurol. 2006;59(6):912–21.

8. Tripoli E, Giammanco M, Tabacchi G, Di Majo D, Giammanco S, La Guardia M. The phenolic compounds of olive oil: structure, biological activity and beneficial effects on human health. Nutr Res Rev. 2005;18(1):98–112.

9. Vissers MN, Zock PL, Katan MB. Bioavailability and antioxidant effects of olive oil phenols in humans: a review. Eur J Clin Nutr. 2004;58(6):955–65.

10. Tuck KL, Hayball PJ. Major phenolic compounds in olive oil: metabolism and health effects. J Nutr Biochem. 2002;13(11):636–44.

11. Cicerale S, Lucas L, Keast R. Biological activities of phenolic compounds present in virgin olive oil. Int J Mol Sci. 2010;11(2):458–79.

12. Alkhalifa AE, Al-Ghraiybah NF, Kaddoumi A. Extra-Virgin Olive Oil in Alzheimer’s Disease: A Comprehensive Review of Cellular, Animal, and Clinical Studies. Int J Mol Sci. 2024;25(3).

13. Abdallah IM, Al-Shami KM, Alkhalifa AE, Al-Ghraiybah NF, Guillaume C, Kaddoumi A. Comparison of Oleocanthal-Low EVOO and Oleocanthal against Amyloid-beta and Related Pathology in a Mouse Model of Alzheimer’s Disease. Molecules. 2023;28(3).

14. Qosa H, Mohamed LA, Batarseh YS, Alqahtani S, Ibrahim B, LeVine H, 3rd, et al. Extra-virgin olive oil attenuates amyloid-beta and tau pathologies in the brains of TgSwDI mice. J Nutr Biochem. 2015;26(12):1479–90.

15. Batarseh YS, Kaddoumi A. Oleocanthal-rich extra-virgin olive oil enhances donepezil effect by reducing amyloid-beta load and related toxicity in a mouse model of Alzheimer’s disease. J Nutr Biochem. 2018;55:113–23.

16. Al Rihani SB, Darakjian LI, Kaddoumi A. Oleocanthal-Rich Extra-Virgin Olive Oil Restores the Blood-Brain Barrier Function through NLRP3 Inflammasome Inhibition Simultaneously with Autophagy Induction in TgSwDI Mice. ACS Chem Neurosci. 2019;10(8):3543–54.

17. Guasch-Ferre M, Li Y, Willett WC, Sun Q, Sampson L, Salas-Salvado J, et al. Consumption of Olive Oil and Risk of Total and Cause-Specific Mortality Among U.S. Adults. J Am Coll Cardiol. 2022;79(2):101–12.

18. Tsolaki M, Lazarou E, Kozori M, Petridou N, Tabakis I, Lazarou I, et al. A Randomized Clinical Trial of Greek High Phenolic Early Harvest Extra Virgin Olive Oil in Mild Cognitive Impairment: The MICOIL Pilot Study. J Alzheimers Dis. 2020;78(2):801–17.

19. Tzekaki EE, Tsolaki M, Geromichalos GD, Pantazaki Alpha A. Extra Virgin Olive Oil consumption from Mild Cognitive Impairment patients attenuates oxidative and nitrative stress reflecting on the reduction of the PARP levels and DNA damage. Exp Gerontol. 2021;156:111621.

20. Kaddoumi A, Denney TS, Jr., Deshpande G, Robinson JL, Beyers RJ, Redden DT, et al. Extra-Virgin Olive Oil Enhances the Blood-Brain Barrier Function in Mild Cognitive Impairment: A Randomized Controlled Trial. Nutrients. 2022;14(23).

21. Toledo JB, Arnold M, Kastenmuller G, Chang R, Baillie RA, Han X, et al. Metabolic network failures in Alzheimer’s disease: A biochemical road map. Alzheimers Dement. 2017;13(9):965–84.

22. Borkowski K, Taha AY, Pedersen TL, De Jager PL, Bennett DA, Arnold M, et al. Serum metabolomic biomarkers of perceptual speed in cognitively normal and mildly impaired subjects with fasting state stratification. Sci Rep. 2021;11(1):18964.

23. Borkowski K, Yin C, Kindt A, Liang N, de Lange E, Blach C, et al. Metabolic alteration in oxylipins and endocannabinoids point to an important role for soluble epoxide hydrolase and inflammation in Alzheimer’s disease-finding from Alzheimer’s Disease Neuroimaging Initiative. Alzheimers Res Ther. 2026;18(1):21.

24. Hossain MS, Leone A, Pratico D. The effect of extravirgin olive oil on the plasma metabolome of aged htau mice, a model of human tauopathy. Front Nutr. 2026;13:1847577.

25. Rita L, Neumann NR, Laponogov I, Gonzalez G, Veselkov D, Pratico D, et al. Alzheimer’s disease: using gene/protein network machine learning for molecule discovery in olive oil. Hum Genomics. 2023;17(1):57.

26. Gomez-Pascual A, Naccache T, Xu J, Hooshmand K, Wretlind A, Gabrielli M, et al. Paired plasma lipidomics and proteomics analysis in the conversion from mild cognitive impairment to Alzheimer’s disease. Comput Biol Med. 2024;176:108588.

27. Puopolo T, Seeram NP, Liu C. Chloroform/Methanol Protein Extraction and In-solution Trypsin Digestion Protocol for Bottom-up Proteomics Analysis. Bio Protoc. 2024;14(16):e5055.

28. Rappsilber J, Mann M, Ishihama Y. Protocol for micro-purification, enrichment, pre-fractionation and storage of peptides for proteomics using StageTips. Nat Protoc. 2007;2(8):1896–906.

29. Pedersen TL, Newman JW. Establishing and Performing Targeted Multi-residue Analysis for Lipid Mediators and Fatty Acids in Small Clinical Plasma Samples. Methods Mol Biol. 2018;1730:175–212.

30. Benjamini YHY. Controlling the False Discovery Rate: A Practical and Powerful Approach to Multiple Testing. Journal of the Royal Statistical Society: Series B (Methodological). 1995;57(1):289–300.

31. Ritchie ME, Phipson B, Wu D, Hu Y, Law CW, Shi W, et al. limma powers differential expression analyses for RNA-sequencing and microarray studies. Nucleic Acids Res. 2015;43(7):e47.

32. Yeung J, Tourdot BE, Fernandez-Perez P, Vesci J, Ren J, Smyrniotis CJ, et al. Platelet 12-LOX is essential for FcgammaRIIa-mediated platelet activation. Blood. 2014;124(14):2271– 9.

33. Van Doren L, Nguyen N, Garzia C, Fletcher EK, Stevenson R, Jaramillo D, et al. Lipid Receptor GPR31 (G-Protein-Coupled Receptor 31) Regulates Platelet Reactivity and Thrombosis Without Affecting Hemostasis. Arterioscler Thromb Vasc Biol. 2021;41(1):e33– e45.

34. Meng L, Jin H, Yulug B, Altay O, Li X, Hanoglu L, et al. Multi-omics analysis reveals the key factors involved in the severity of the Alzheimer’s disease. Alzheimers Res Ther. 2024;16(1):213.

35. Hasantari I, Nicolas N, Alzieu P, Leval L, Shalabi A, Grolleau S, et al. Factor H’s Control of Complement Activation Emerges as a Significant and Promising Therapeutic Target for Alzheimer’s Disease Treatment. Int J Mol Sci. 2024;25(4).

36. Cortes-Canteli M, Paul J, Norris EH, Bronstein R, Ahn HJ, Zamolodchikov D, et al. Fibrinogen and beta-amyloid association alters thrombosis and fibrinolysis: a possible contributing factor to Alzheimer’s disease. Neuron. 2010;66(5):695–709.

37. Mutimer CA, Keragala CB, Markus HS, Werring DJ, Cloud GC, Medcalf RL. Cerebral Amyloid Angiopathy and the Fibrinolytic System: Is Plasmin a Therapeutic Target? Stroke. 2021;52(8):2707–14.

38. Guo X, Zhang G, Peng Q, Huang L, Zhang Z, Zhang Z. Emerging Roles of Meningeal Lymphatic Vessels in Alzheimer’s Disease. J Alzheimers Dis. 2023;94(s1):S355–S66.

39. Ponomarenko AI, Tyrtyshnaia AA, Pislyagin EA, Dyuizen IV, Sultanov RM, Manzhulo IV. N-docosahexaenoylethanolamine reduces neuroinflammation and cognitive impairment after mild traumatic brain injury in rats. Sci Rep. 2021;11(1):756.

40. Colizzi M, Bortoletto R, Colli C, Bonomo E, Pagliaro D, Maso E, et al. Therapeutic effect of palmitoylethanolamide in cognitive decline: A systematic review and preliminary meta-analysis of preclinical and clinical evidence. Front Psychiatry. 2022;13:1038122.

41. Liu X, Gebremedhin D, Harder DR, Koehler RC. Contribution of epoxyeicosatrienoic acids to the cerebral blood flow response to hypoxemia. J Appl Physiol (1985). 2015;119(10):1202–9.

42. Endres K. Apolipoprotein A1, the neglected relative of Apolipoprotein E and its potential role in Alzheimer’s disease. Neural Regen Res. 2021;16(11):2141–8.

43. Wu M, Cheng Y, Zhang R, Han W, Jiang H, Bi C, et al. Molecular mechanism and therapeutic strategy of bile acids in Alzheimer’s disease from the emerging perspective of the microbiota-gut-brain axis. Biomed Pharmacother. 2024;178:117228.

44. Mulak A. Bile Acids as Key Modulators of the Brain-Gut-Microbiota Axis in Alzheimer’s Disease. J Alzheimers Dis. 2021;84(2):461–77.

45. Panula P, Nuutinen S. The histaminergic network in the brain: basic organization and role in disease. Nat Rev Neurosci. 2013;14(7):472–87.

46. Haas HL, Sergeeva OA, Selbach O. Histamine in the nervous system. Physiol Rev. 2008;88(3):1183–241.

47. Cristino L, Bisogno T, Di Marzo V. Cannabinoids and the expanded endocannabinoid system in neurological disorders. Nat Rev Neurol. 2020;16(1):9–29.

48. Zamolodchikov D, Berk-Rauch HE, Oren DA, Stor DS, Singh PK, Kawasaki M, et al. Biochemical and structural analysis of the interaction between beta-amyloid and fibrinogen. Blood. 2016;128(8):1144–51.

49. Cortes-Canteli M, Zamolodchikov D, Ahn HJ, Strickland S, Norris EH. Fibrinogen and altered hemostasis in Alzheimer’s disease. J Alzheimers Dis. 2012;32(3):599–608.

50. Hong S, Beja-Glasser VF, Nfonoyim BM, Frouin A, Li S, Ramakrishnan S, et al. Complement and microglia mediate early synapse loss in Alzheimer mouse models. Science. 2016;352(6286):712–6.

51. Martins D, Veronese M, van Wamelen D, Shan L, Howes O, Hampshire A, et al. Mapping histamine pathway networks in the human brain across cognition and psychiatric disorders. Nature Mental Health. 2026;4(5):816–28.

52. Wang J, Zhang Y, Wu Q, Zhong Y, Xu Z, Yang J. Interactions of bile acids and gut microbiota modulate neurological health: a comprehensive review on mechanisms and therapeutic potential of dietary phytochemicals. Front Microbiol. 2026;17:1757551.

