## Supplementary figures for "Plasma Multiomics Signatures of Olive Oil Consumption in Mild Cognitive Impairment"

* Author to whom correspondence should be addressed: akaddoumi@augusta.edu
Department of Pharmacology and Toxicology, Medical College of Georgia, Augusta University, 1201 Goss Lane, Augusta, GA 30912. Phone +1-706-723-4439

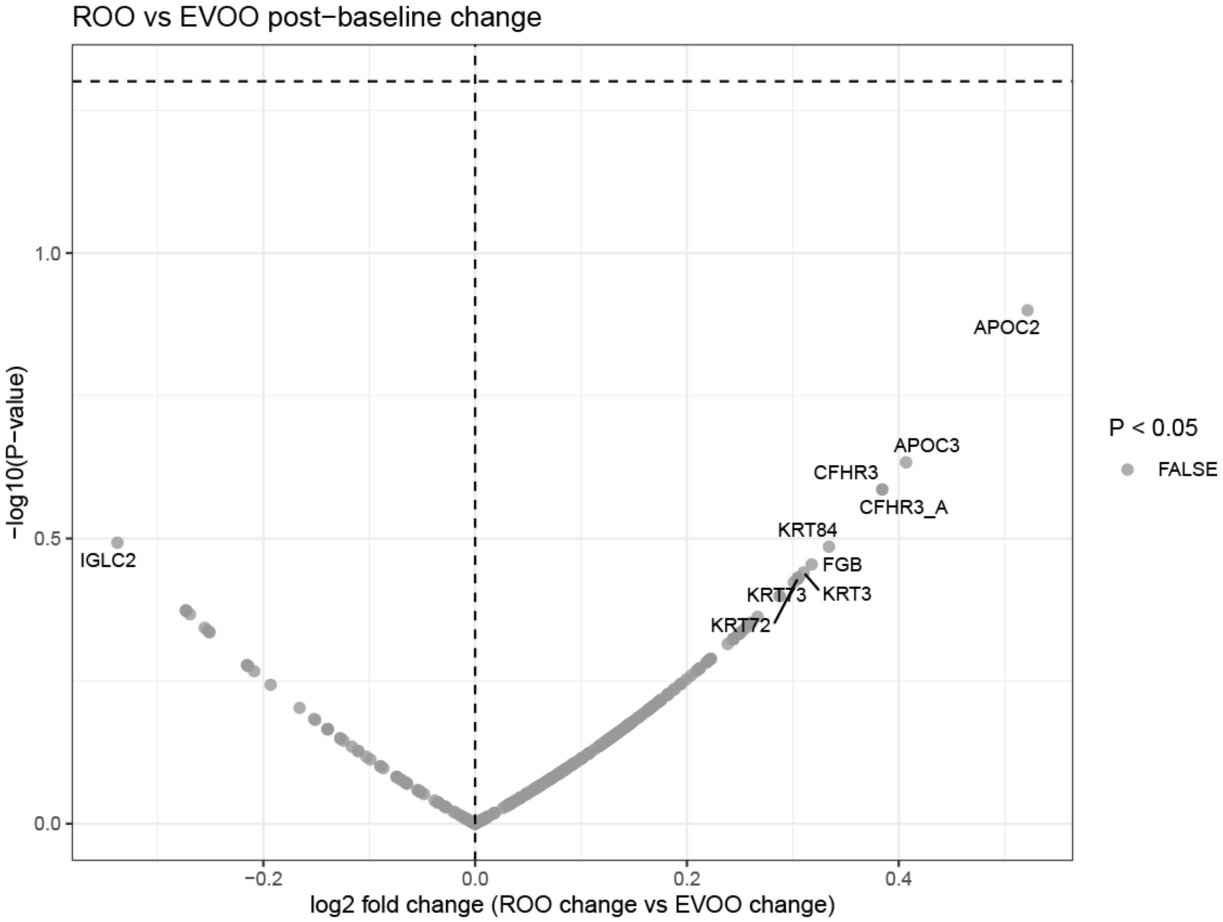


**Figure S1.** Volcano plot showing changes in proteomic profiles of the EVOO and ROO groups after 6 months of olive oil consumption.

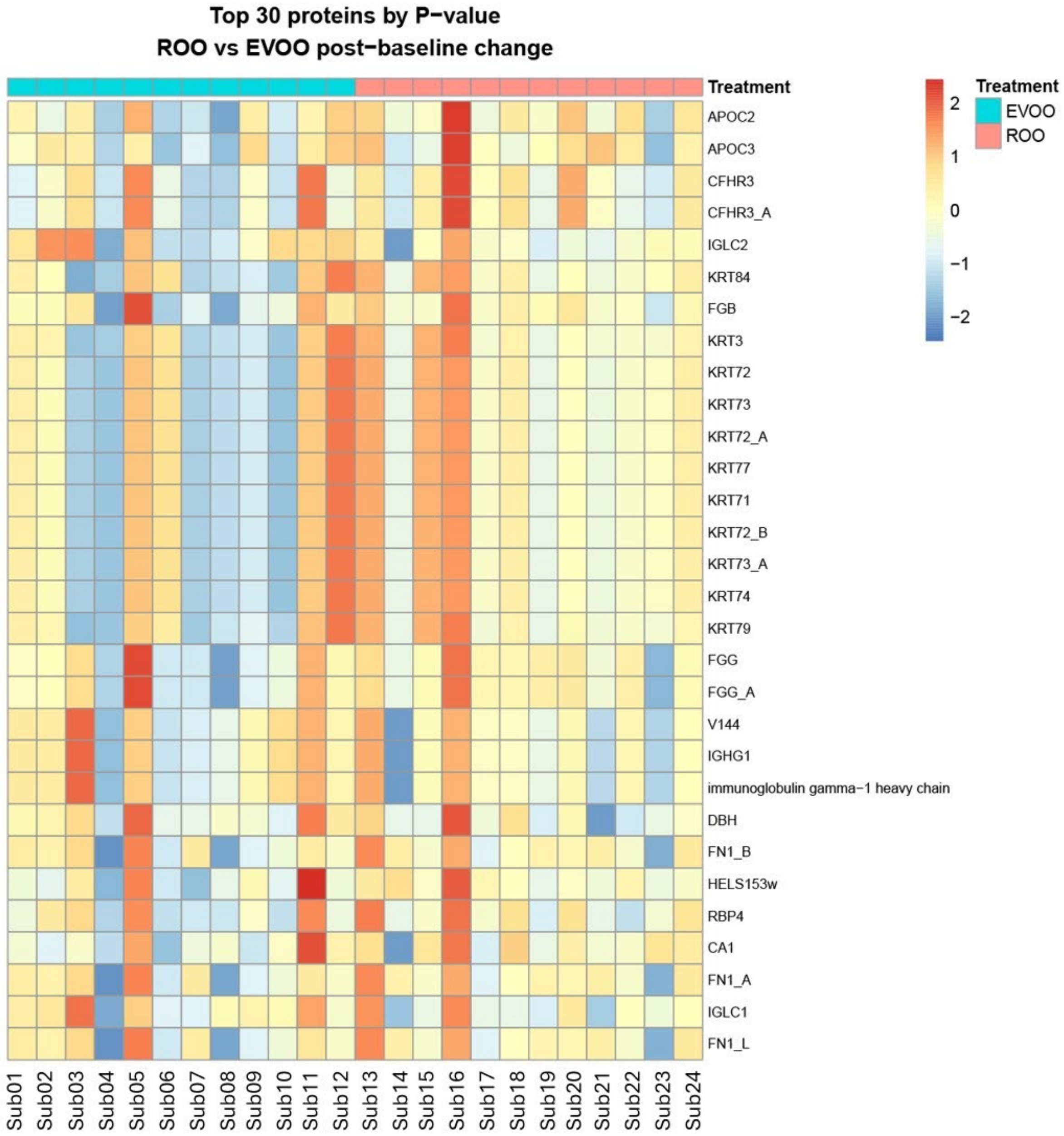


**Figure S2.** Heatmap profile showing changes in proteomic profiles of the EVOO and ROO groups after 6 months of olive oil consumption.

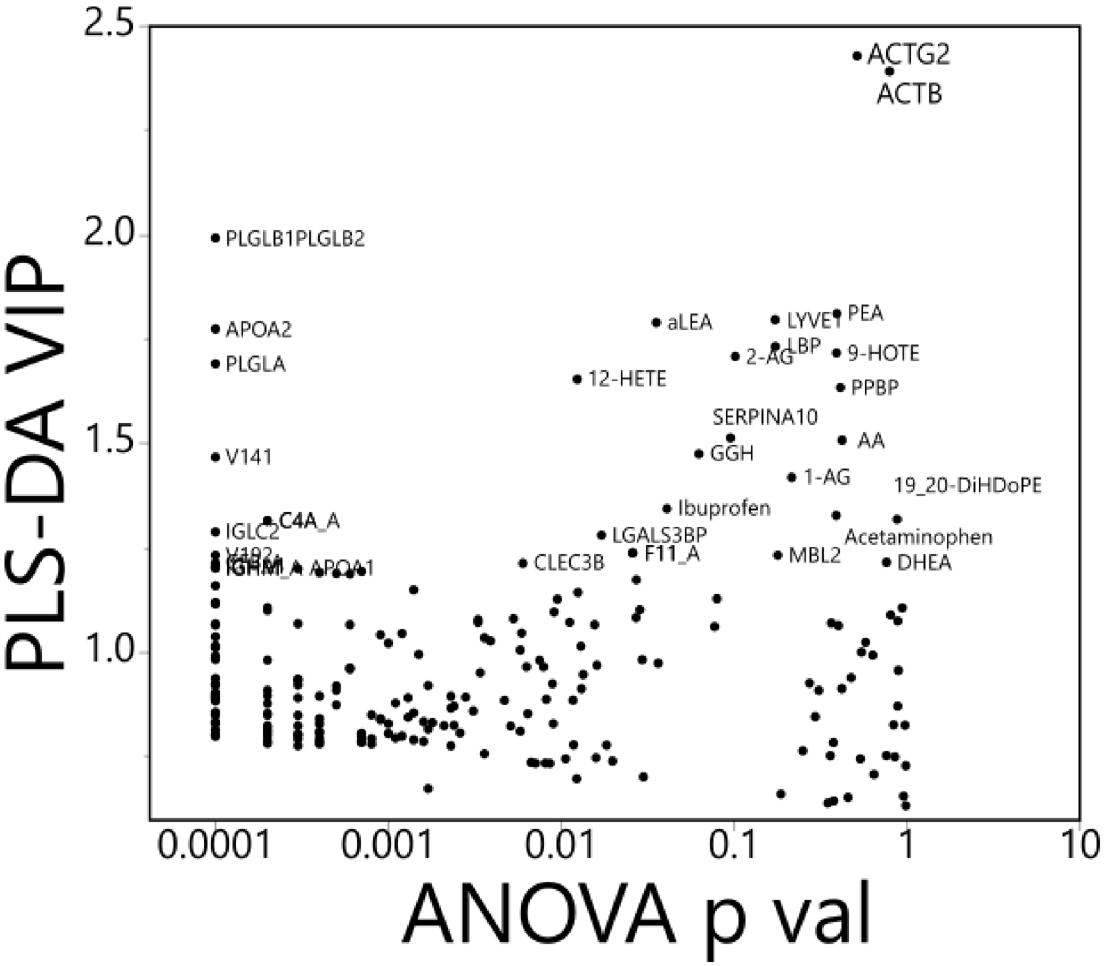


**Figure S3.** Relationship between PLS-DA VIP scores and ANOVA p-values.

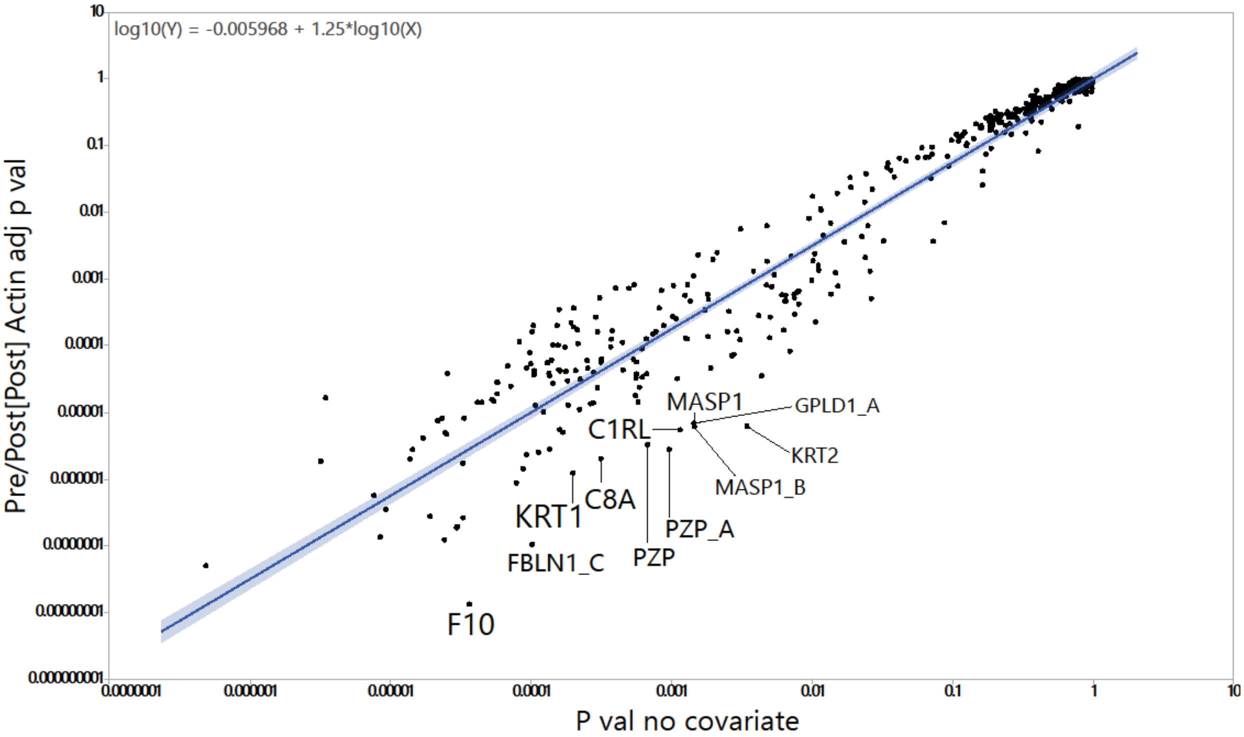


**Figure S4.** Relationship between ANOVA p-values in models with and without ACTG2 adjustment.
